# Gold nanoparticles act as a second neutron absorber rather than a nanoscale radiosensitizer in boron neutron capture therapy

**DOI:** 10.64898/2026.12.11.773282

**Authors:** Ishan Pathak, Saanvi Cheruku, Khushii Ssharma, Dev Goel, Naina Bajaj, Dylan McLean, Alessandro Hammond, James J. Sohn

## Abstract

Boron uptake in tumors treated with boron neutron capture therapy (BNCT) is heterogeneous. Using gold nanoparticles (GNPs) as an adjunct has been introduced, but dosage of gold added in a BNCT field has not been quantified. This study used TOPAS 3.9 (Geant4 10.7) to test whether GNPs enhance the tumor dose in BNCT at organ and cellular level. The organ-scale model used a tissue phantom, tumor containing 50 ppm or 20 ppm of enriched ^10^B at 3 cm or 8 cm depth, idealized 1/E epithermal beam both with and without IAEA level contamination, and gold at 5–20 mg Au/g. The cell-scale model used single GNPs (10–50 nm) driven by the tumor particle spectra and by ^198^Au decay. At 50 ppm boron, gold raised the physical tumor dose during irradiation by 1.8 ± 0.2%, 3.2 ± 0.3% and 6.0 ± 0.4% at 5, 10 and 20 mg Au/g. ^197^Au capture removed boron dose (−2.7% at 20 mg Au/g) and its capture gammas raised the electron dose (+45%), leaving the relative biological effectiveness (RBE)-weighted dose unchanged (+0.1 ± 0.3%). After accounting for Au decay within the tumor, the total gain in tumor dose was 5.3–17.7% and in RBE-weighted dose (time-integrated, weight 1.0) 1.1–3.7%. Gold at 20 mg Au/g increased the RBE-weighted tumor dose by 3.8 ± 0.5% during irradiation and 11.6 ± 0.6% when the decay was added in at 20 ppm B. Most of the additional prompt electron dose in BNCT is not from photoelectric or Auger emission, but is from ^197^Au capture gamma. The biggest gain is the ^198^Au decay dose, which assumes gold retention, and is dependent on the weighting of low-dose-rate dose, so it is reported separately. The gains take 10–20 mg Au/g in the tumor, and the nanoscale hot spot is negligible.

## 1. Introduction

Boron neutron capture therapy (BNCT) is a binary modality. A boron-10 carrier, usually boronophenylalanine (BPA), accumulates preferentially in tumor cells, and the target is then irradiated with thermal neutrons or with epithermal neutrons that thermalize at depth [1, 2]. Neutron capture by ^10^B has two branches,

^10^B + n_th → ^4^He (1.47 MeV) + ^7^Li (0.84 MeV) + γ (0.478 MeV), 94% branch

^10^B + n_th → ^4^He (1.78 MeV) + ^7^Li (1.01 MeV), 6% branch

The thermal cross section for this capture has a value of approximately 3840 b [3] which is very high compared with the thermal cross section of the main tissue nuclides. The range of the alpha particle and the ^7^Li ion is 5–9 µm [1] and thus the dose within that cell is essentially confined to the cell which contained the boron atom. Both particles have high linear energy transfer (LET), for which the oxygen enhancement ratio (OER) is close to unity [4]. The boron dose therefore does not depend on oxygenation once the boron is in the cell [5].

The conventional decomposition of BNCT dose into the boron dose, the nitrogen dose received from the 0.58 MeV proton of ^14^N(n,p)^14^C, the photon dose (mostly, 2.22 MeV gamma from ^1^H(n,γ)^2^H), and the fast-neutron dose (from recoil protons) has been performed with each dose having its own biological effectiveness [2]. Only the boron dose is tumor-selective.

The large cross section for the photoelectric effect makes high-Z nanoparticles more efficient at depositing energy in the medium. The energies of the photoelectron and the cascade of Auger electrons from gold (Z = 79) are in the 10s of eV to several keV and are in the nanometer to the micrometer range [6, 7]. In the case of tumor enhanced kilovoltage radiotherapy, using gold nanoparticles (GNPs) in mice, the enhancement is found to be significant [8] and for kilovoltage and low-energy brachytherapy sources, the enhancement is predicted to be large, while for megavoltage photons, the enhancement is only a few percent [9–11]. This effect is very photon energy dependent and the range of the ejected electrons varies depending on the type of irradiation: kilovoltage, megavoltage and proton [12]. Multiscale Monte Carlo (MC) models have also been developed to correlate the photon field on the tumor scale with the dose on the cell scale, which reveal that the nuclear dose enhancement is also dependent on the location of gold in the cell and cell and nuclear sizes [13–15].

The main applications of combining gold with BNCT have been as a boron carrier; carborane-functionalized and boron-loaded GNPs have been developed and tested in vitro and in vivo [16–18]. Under both x-ray and BNCT irradiation, trimetallic Au–Fe–B nanoparticles were seen to radio-sensitize in vitro [19], but in BNCT the action is through the boron carried within the particle, and the contribution from the gold has not been separated out. The fast-neutron irradiation is not a BNCT field, yet gold nanoparticles (GNPs) helped up to 1.8-fold sensitize hepatocellular carcinoma cells to fast-neutron irradiation in vitro [20]. In a BNCT setting, one direct test (neutrons, ~50 nm GNPs, BPA in glioblastoma cells), demonstrated no effect of the presence of the gold on BNCT efficiency and employed the 412 keV γ of activated gold for dosimetry [21].

There are three possible pathways to dose benefit in the physics. Gold might absorb photons from the internal capture-gamma field and release short-range electrons near the particle. Thermal neutrons are captured by gold; the cross section for ^197^Au(n,γ)^198^Au is 98.7 b and a resonance is observed at 4.9 eV [3] which may contribute to dose in the tumor. The capture-produced ^198^Au is a beta emitter with a half-life of 2.7 days and ^198^Au nanoparticles are developed as a radiotherapy agent in themselves [22]. Gold capture also depletes ^10^B of neutrons that it would otherwise capture. To date, these competing effects have not been quantified, to our knowledge, in a BNCT field.

We used a multiscale MC model to test whether GNPs increase the tumor dose in BNCT, first as a bulk addition to the tumor and then through their position relative to the cell nucleus.

## 2. Materials and Methods

All MC simulations used TOol for PArticle Simulation (TOPAS) 3.9 [23,24] built on Geant4 10.7 patch 03 [25–27], run as an x86-64 build on a 10-core Apple M5 computer (7–9 worker threads). The 10^6^-history organ-scale run required 15–45 min. No variance reduction was used. All simulations were analog, and every particle weight was 1. Reporting follows the American Association of Physicists in Medicine (AAPM) Task Group 268 (TG-268) guidelines for Monte Carlo (MC) studies [28] (Table S1). The multiscale workflow is summarized in Fig. 1.

**Figure 1.**
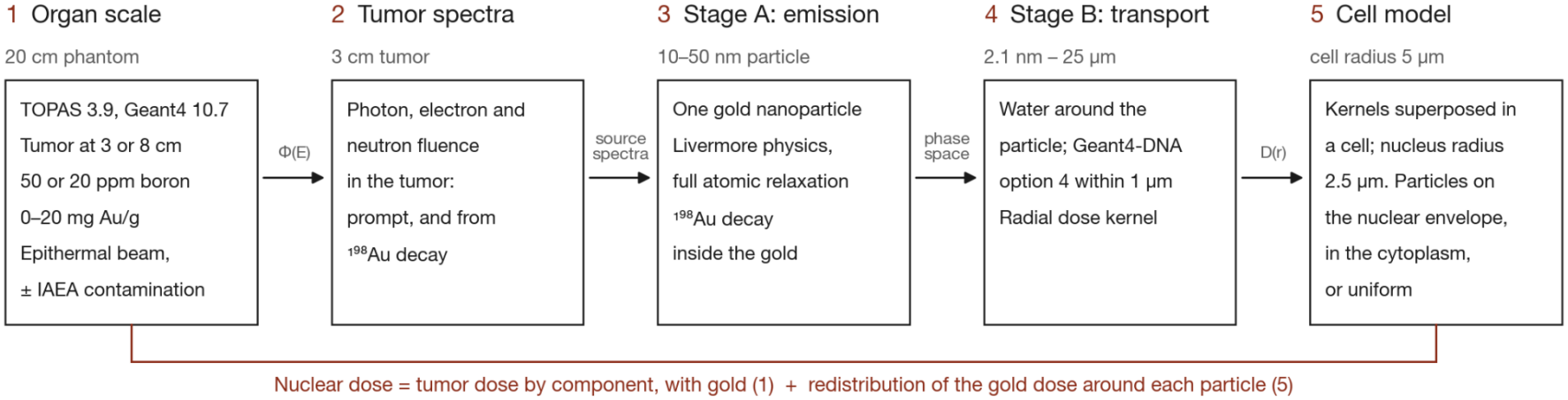
Multiscale workflow. The organ-scale model gives the tumor dose by component and the particle spectra in the tumor; these drive the single-nanoparticle emission (stage A) and transport (stage B) simulations, whose dose kernels are superposed in a cell model. The cell model adds the redistribution of locally deposited gold dose to the organ-scale tissue-average result.

The physics list has been constructed using Geant4 modules: g4em-livermore for the electromagnetic transport; g4h-phy_QGSP_BIC_HP and g4h-elastic_HP for neutron and hadron interactions; g4ion-binarycascade and g4stopping for ions; and g4decay. Neutrons below 20 MeV were transported with the high-precision models and the G4NDL 4.6 data library, which is derived from JEFF-3.3 [3,29]. The thermal (0.0253 eV) cross sections in this library are 3842.6 b for ^10^B(n,α) and 98.67 b for ^197^Au(n,γ), and the gold resonance peaks at 3.2 × 10^4^ b at 4.906 eV. The Livermore models and evaluated data from the G4EMLOW 7.13 library: the EPDL97 photon data [30] and the EEDL electron data [31] and the EADL atomic-relaxation data [32] were used for photon and electron interactions. Hydrogen was treated as a free gas for thermal neutron scattering. Geant4 10.7 includes bound-atom scattering laws (S(α,β)) for hydrogen in water, but TOPAS 3.9 provides no physics module that enables them. The default range cut (50 µm) was used for organ scale runs.

Two changes were made to the gold arms (see below) and the same changes were made to their trace-gold counterparts. Neutron capture de-excitation used the PhotonEvaporation model instead of the evaluated capture final states: in G4NDL 4.6 the final states of ^197^Au(n,γ) emit 4.81 MeV of gamma energy per capture against a Q-value of 6.51 MeV, which PhotonEvaporation reproduces (6.51 MeV, including conversion electrons). Radioactive decay (g4radioactivedecay) was added so that the ^198^Au produced by capture decays (half-life 2.7 d [22]). The decay happens at rest within the same history. The scored decay dose is therefore the time-integrated dose of complete decay, and it assumes that all gold stays in the tumor. This dose was scored and is reported separately from the prompt dose. Doses are reported as dose to medium and were not converted to dose to water. The gold arms are the exception, where dose is reported to the gold-free tissue as described below.

The homogeneous tissue phantom was 20 × 20 × 20 cm^3^, with its entrance face located 15 cm from the source plane, and located behind a lead annular collimator (inner radius 6 cm, outer radius 15 cm, 10 cm thick). Tumors were placed at a depth of 3 cm, centered on the beam axis with a size of 3 × 3 × 3 cm^3^. The tumor-to-reference dose ratio (T:R) is the tumor dose divided by the dose in a healthy-tissue reference volume. The reference volume is a cube of the same size and depth as the tumor, centered 3.2 cm off axis with a 2 mm gap between the two cubes (Fig. 2). The 3 cm depth corresponds to a superficial or intraoperatively exposed tumor [33], while a pancreatic tumor irradiated through the abdominal wall lies deeper. The same procedure was repeated at 8 cm depth for the tumor and reference volume to test the result when the thermal field is weaker compared to the photon field: enriched, boron-free and gold arms (10 mg Au/g and 20 mg Au/g, seed-paired). This study is not designed to address the issue of patient anatomy.

**Figure 2.**
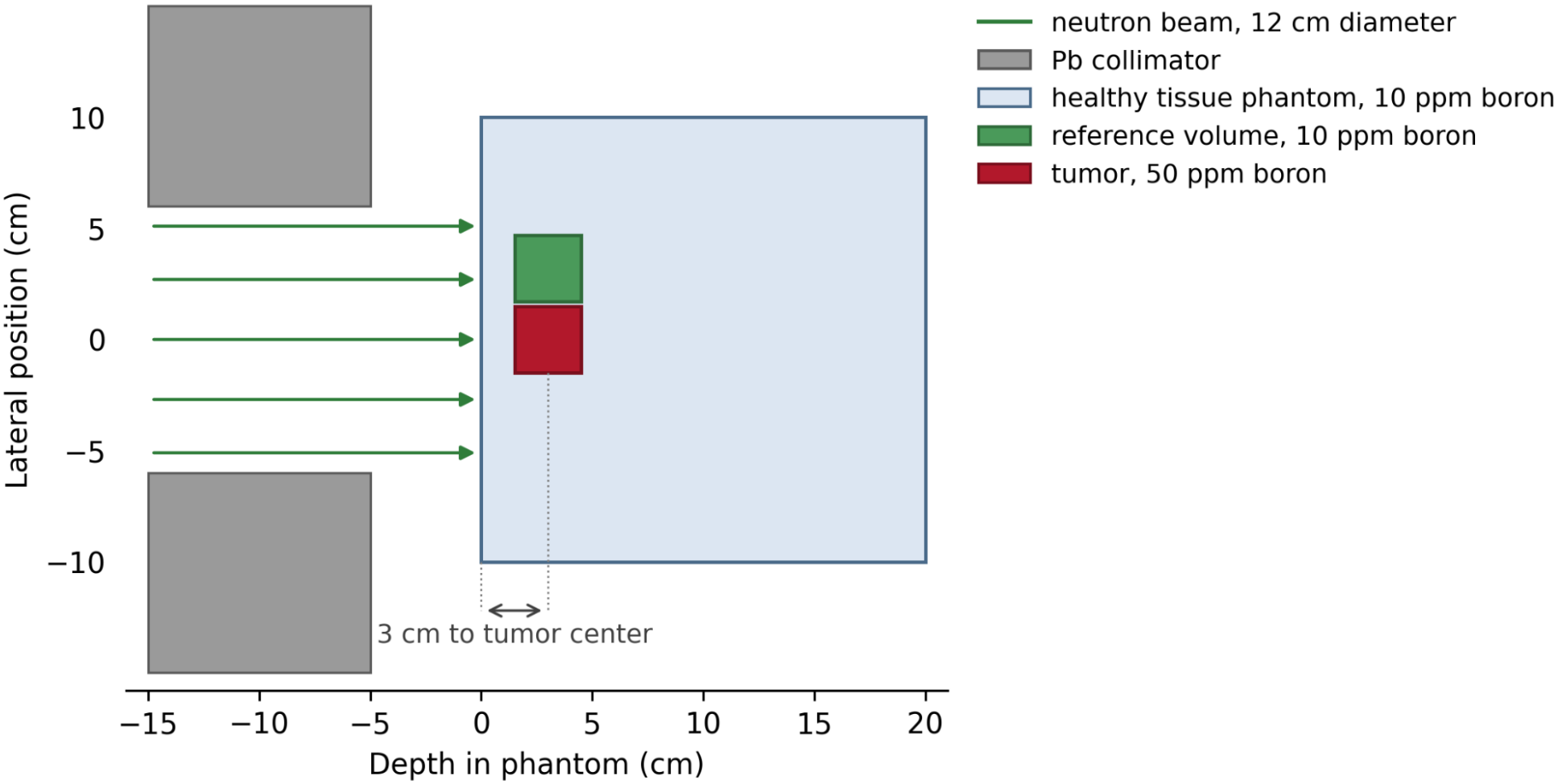
Organ-scale geometry, to scale: collimator, phantom, tumor and healthy reference volume. Depths are measured from the phantom surface to the center of each volume.

Tissue was modeled with the simplified four-element composition of Table 1, not taken from a reference tissue (it omits chlorine, a capture-gamma source), and its nitrogen content sets the ^14^N(n,p) dose in proportion. Tumor tissue carried 50 ppm boron by weight and healthy tissue 10 ppm. This 5:1 ratio is higher than the mean tumor-to-normal ratio of 2.97 ± 0.79 measured with ^18^F-BPA positron emission tomography (PET) in nine patients with head and neck cancer or malignant glioma [34]. It is also higher than the ratio of 2.5 commonly used to select patients [35]. Boron in healthy tissue mainly affects the dose in the reference volume and therefore the T:R. BPA was assumed to be the boron carrier. Boron was enriched to 96 atom% ^10^B, within the range reported for ^10^B-enriched BPA (>95%) [36]. The compound biological effectiveness (CBE) factors used below are BPA values, 3.8 for tumor and 1.3 for normal tissue. The value of 1.3 is the normal-brain value and was applied here to all normal tissue. The gold arms were repeated with the 20 ppm tumor boron (trace-gold, 10 and 20 mg Au/g, seed-paired) which is near the ~20 µg/g usually quoted as required for BNCT [1].

**Table 1.**
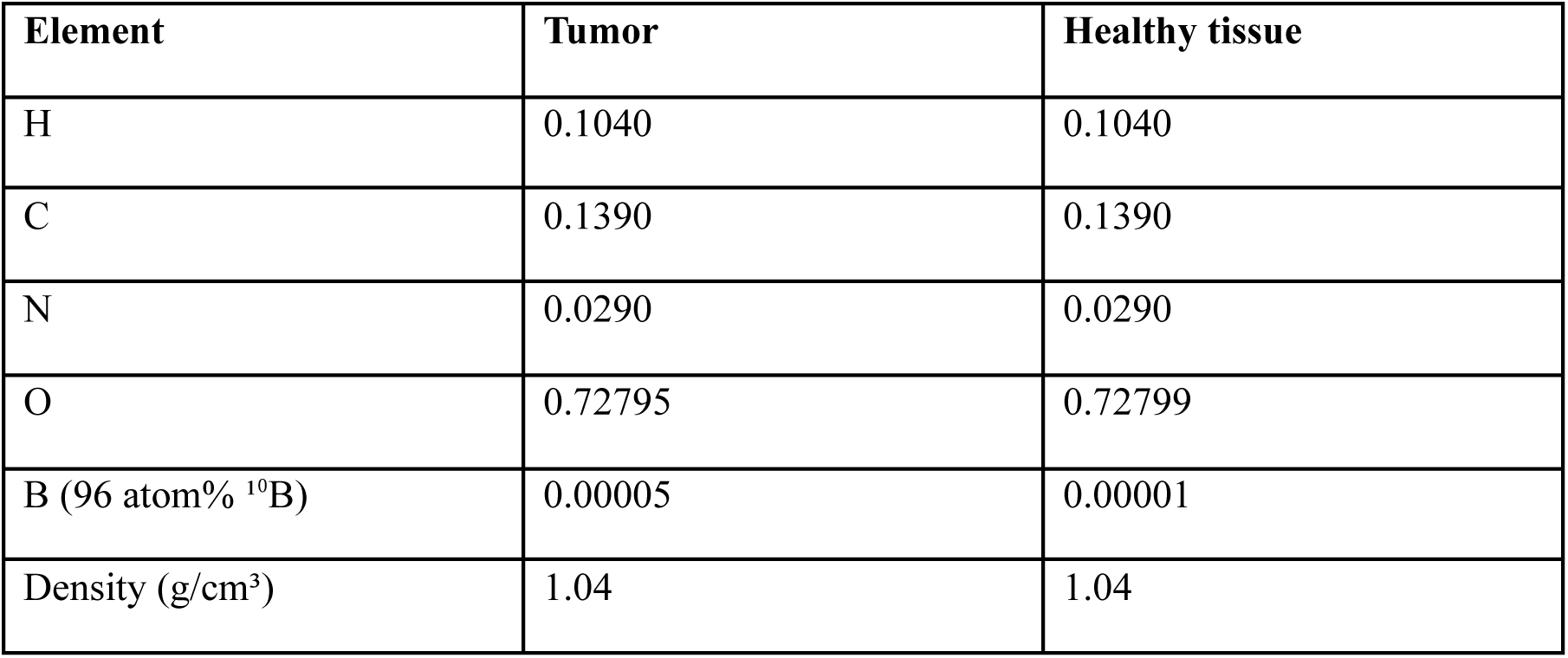
Material compositions (mass fractions).

| **Element** | **Tumor** | **Healthy tissue** |
|---|---|---|
| H | 0.1040 | 0.1040 |
| C | 0.1390 | 0.1390 |
| N | 0.0290 | 0.0290 |
| O | 0.72795 | 0.72799 |
| B (96 atom% <sup>10</sup>B) | 0.00005 | 0.00001 |
| Density (g/cm<sup>3</sup>) | 1.04 | 1.04 |

The ^10^B number density is increased 5.19 times by enrichment (not 4.82 times), because concentration is specified by mass and enriched boron has the lower molar mass.

The gold arms were homogenized in the tumor at concentrations of 5, 10 and 20 mg Au/g of tissue, which bracket the 7 mg Au/g of tissue achieved in mouse tumors [8] and 7 and 18 mg Au/g of tissue used in previous MC studies [9,10]. 20 mg Au/g is an intentional upper bound. It is around 400 times the tumor boron concentration by mass or about 21 Au atoms per ^10^B atom at 50 ppm boron. Healthy tissue contained no gold. Gold was added to the tissue rather than substituted for an element; all mass fractions of the tissue were multiplied by (1 − w) where w is the mass fraction of gold and the density was assumed to be ideal mixing with gold at 19.32 g/cm^3^ (1.045, 1.050 and 1.060 g/cm^3^). The number densities of boron and hydrogen remain within 0.11% of the tissue in the gold-free tumor, and the amount of boron per gram of tissue is not affected, but the amount of boron per gram of gold–tissue mixture is reduced by (1 − w); this is the reason why gold-arm doses are reported to the tissue and not to the gold–tissue mixture (see below). For paired comparisons (see below) a trace-gold arm (mass fraction 10^−9^) with the same list of elements was used as a standard.

The primary beam was parallel and 12 cm in diameter, and the idealized epithermal spectrum: fluence per unit energy proportional to 1/E, in the range of energy used to define an epithermal BNCT beam (0.5 eV to 10 keV) [37]. It was sampled as 512 lines of equal weight, at the logarithmic centers of 512 intervals of equal lethargy. A phase-space record confirmed that the sampled energies were flat per unit lethargy within Poisson accuracy. This clean beam does not represent any specific facility; no facility spectrum tabulated was available for us.

Beam contamination. The contamination of epithermal beams per epithermal neutron, that is, the fast-neutron (> 10 keV) and photon tissue kerma, is as indicated in International Atomic Energy Agency (IAEA) Technical Document (TECDOC) 1223, target 2 × 10^−13^ Gy cm^2^ each, up to 13 × 10^−13^ Gy cm^2^ in the facilities reviewed, and the target thermal-to-epithermal flux ratio is 0.05 [37]. Each component was simulated separately in the same geometry. Fast neutrons had a 1/E spectrum from 10 keV to 2 MeV. Photons were a 2.223 MeV line, the hydrogen capture gamma from moderators and shields. Thermal neutrons were a 293.6 K Maxwellian below 0.5 eV. The fast-neutron and photon components were weighted by their free-beam tissue kerma per unit fluence. This kerma was 1.115 × 10^−11^ Gy cm^2^ per fast neutron, from a 2 mm tissue slab in vacuum, and 8.906 × 10^−12^ Gy cm^2^ per photon, from National Institute of Standards and Technology (NIST) mass energy-absorption coefficients [38]. All three components were then added to the clean-beam result. The levels tested were the IAEA target level and a higher level at the highest point of the range of reported levels (13 × 10^−13^ Gy cm^2^ fast and photon, each with a thermal ratio of 0.05).

Dose to medium was noted in the tumor, in the reference volume and throughout a 50 × 50 × 50 voxel grid throughout the phantom volume. Doses and fluence were scored along the beam axis in a 3 × 3 cm^2^ column divided into 100 bins of 2 mm. The fluence was scored for thermal neutrons (< 0.5 eV) and for all neutrons. Photon, electron and neutron fluence spectra were scored in the tumor.

The dose components were separated by particle filters: alpha particles and ^7^Li ions, the boron component; protons, the proton component (the sum of the nitrogen dose from ^14^N(n,p) protons and the fast-neutron dose from recoil protons); electrons, the photon (gamma) component. On the clean beam, the proton component is almost entirely nitrogen dose (the N-free run removed 99.65% of it; see Results) and is reported as such; the fast-neutron contamination is reported separately in the Results (Table 4). For the gold arms, dose to the gold-free tissue was scored along with dose to medium (DoseToMaterial, which converts each step by the ratio of the tissue’s stopping power to that of the mixture). This is the dose to which the cells are exposed, and dose to the mixture is also divided by the mass of the gold, which at 20 mg Au/g lowers each component by ~2% for this reason alone. Between identical materials this conversion should return a factor of 1.000. TOPAS 3.9 returned 1.000 for the components where this could be checked, but 0.907 for ^7^Li ions. Each component’s conversion factor was therefore taken relative to the trace-gold run of the same seed, which cancels the offset. The dose from ^198^Au decay was selected by ancestry, as the dose from particles descended from a gold nucleus. With decay switched off, this selection returned 10^−4^ of the decay dose. Capture gammas, which descend from the neutron, were not included. Prompt dose from ^197^Au capture gammas (descendants of the neutron) and delayed dose from ^198^Au decay (descendants of the gold nucleus) were scored separately and are reported separately throughout. The same kind of selection gave the dose from ^14^C decay, which was 0.35% of the tumor dose at 50 ppm boron. We removed this dose because the 5730-year half-life places it outside any treatment. Gold and boron captures in the tumor were counted directly, as the number of ^198^Au nuclei and alpha particles produced in the tumor.

Three runs identical in geometry, seed and history count each removed one element, adding its mass fraction to oxygen: boron-free (boron-attributable dose without a particle filter), nitrogen-free (proton sources) and natural-abundance boron (isotopic definition).

The standard deviation of the per-history distribution of a scored quantity (history-by-history method) is reported by TOPAS. The uncertainty on the accumulated sum is the above value multiplied by the square root of N (the number of histories) and all uncertainties are converted accordingly. Unless otherwise stated, uncertainties are one standard deviation (k=1). None of the scored quantities were smoothed, or de-noised, in the results. Organ-scale runs used 10^6^ histories.

A few percent difference between the gold arms is not statistically distinguishable in 10^6^-history runs. Runs with minor variations in the material will not be independent if they use the same seed and the same list of elements. Each gold arm thus was compared to the trace-gold arm on ten common seeds (2 × 10^5^ histories per run), and the uncertainty of each ratio was treated as the standard error over seeds. This improves precision five- to twenty-fold over independent runs. The absolute doses from single runs (Table 2) have the history-by-history standard deviation. Gold-arm comparisons (Tables 3 and 4) have the standard error over seeds of the per-seed ratios. All uncertainties are k=1. All contamination components were paired in 5-seed pairs and per-seed ratios were created by combining paired components.

**Table 2.**
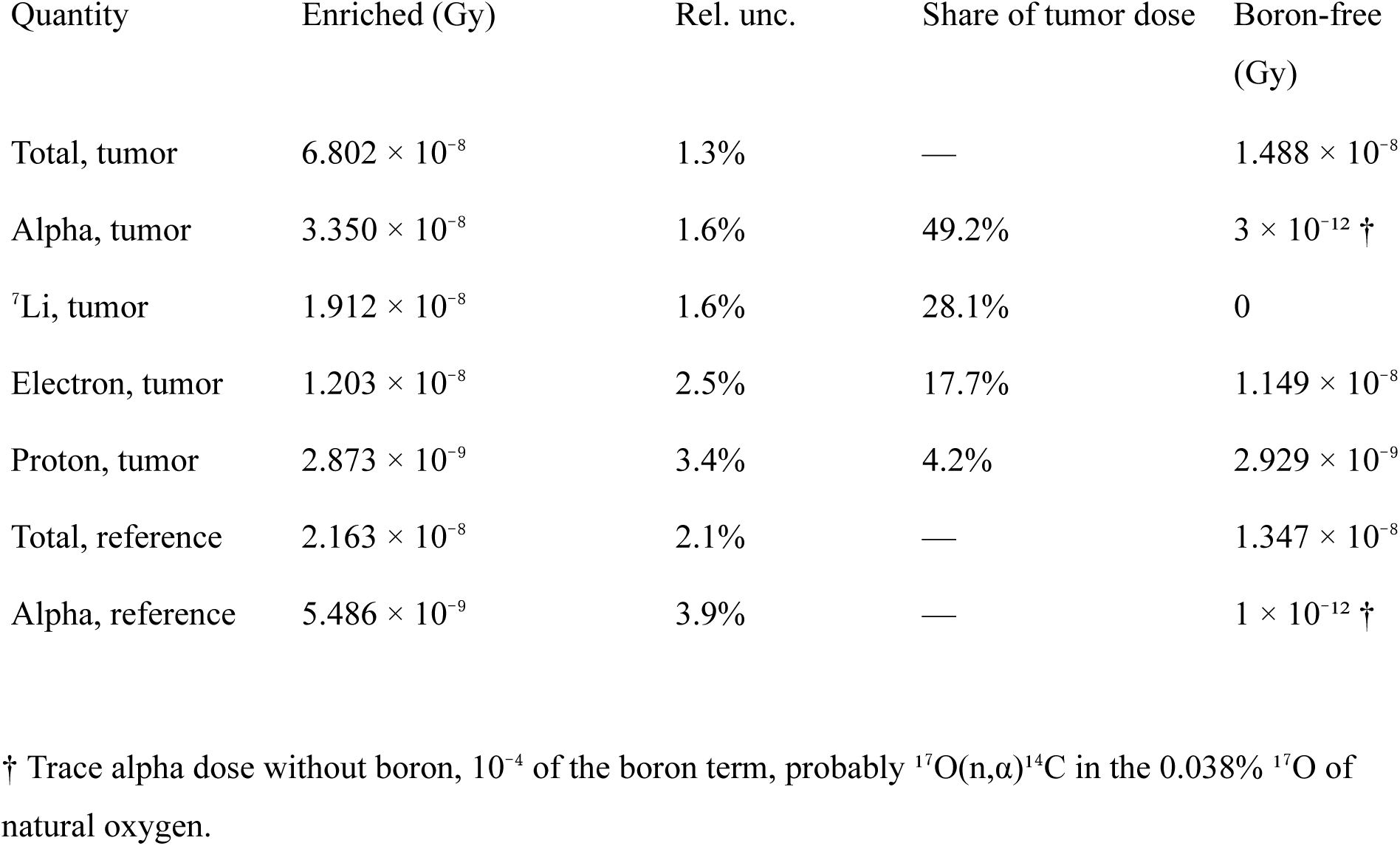
Tumor and reference dose per 10^6^ histories, clean beam, enriched and boron-free.

| Quantity | Enriched (Gy) | Rel. unc. | Share of tumor dose | Boron-free (Gy) |
|---|---|---|---|---|
| Total, tumor | 6.802 × 10<sup>-8</sup> | 1.3% | — | 1.488 × 10<sup>-8</sup> |
| Alpha, tumor | 3.350 × 10<sup>-8</sup> | 1.6% | 49.2% | 3 × 10<sup>-12</sup> † |
| <sup>7</sup>Li, tumor | 1.912 × 10<sup>-8</sup> | 1.6% | 28.1% | 0 |
| Electron, tumor | 1.203 × 10<sup>-8</sup> | 2.5% | 17.7% | 1.149 × 10<sup>-8</sup> |
| Proton, tumor | 2.873 × 10<sup>-9</sup> | 3.4% | 4.2% | 2.929 × 10<sup>-9</sup> |
| Total, reference | 2.163 × 10<sup>-8</sup> | 2.1% | — | 1.347 × 10<sup>-8</sup> |
| Alpha, reference | 5.486 × 10<sup>-9</sup> | 3.9% | — | 1 × 10<sup>-12</sup> † |

† Trace alpha dose without boron, 10<sup>-4</sup> of the boron term, probably <sup>17</sup>O(n,α)<sup>14</sup>C in the 0.038% <sup>17</sup>O of natural oxygen.

**Table 3.** Change in tumor dose when gold is added, relative to the trace-gold run with the same seed (50 ppm enriched boron, tumor at 3 cm depth, clean beam). Percentage change, mean ± standard error of ten seed pairs. Prompt: dose delivered during irradiation. ^198^Au decay: time-integrated dose from decay of the ^198^Au produced by neutron capture, assuming all gold stays in the tumor. Dose to the gold-free tissue unless stated.

|  | 5 mg Au/g | 10 mg Au/g | 20 mg Au/g |
|---|---|---|---|
| Total, prompt | +1.8 ± 0.2 | +3.2 ± 0.3 | +6.0 ± 0.4 |
| Boron (alpha + <sup>7</sup>Li) | −0.8 ± 0.1 | −1.3 ± 0.2 | −2.7 ± 0.2 |
| Electron (photon dose), prompt | +13.7 ± 1.1 | +23.9 ± 1.4 | +45.5 ± 1.6 |
| Proton (<sup>14</sup>N(n,p), nitrogen) | −0.2 ± 0.2 | −1.2 ± 0.3 | −2.4 ± 0.4 |
| RBE-weighted, prompt | +0.1 ± 0.1 | +0.1 ± 0.2 | +0.1 ± 0.3 |
| <sup>198</sup>Au decay, share of tumor dose | 3.2% | 5.9% | 9.9% |
| Total, including<sup>198</sup>Au | +5.3 ± 0.3 | +9.7 ± 0.4 | +17.7 ± 0.5 |
| RBE-weighted, including<sup>198</sup>Au | +1.1 ± 0.1 | +2.1 ± 0.2 | +3.7 ± 0.3 |
| Total, prompt, as dose to the mixture | +1.5 ± 0.2 | +2.5 ± 0.3 | +4.5 ± 0.4 |
| RBE-weighted T:R, prompt | +0.0 ± 0.3 | −0.6 ± 0.5 | −1.4 ± 0.6 |
| RBE-weighted T:R, including<sup>198</sup>Au | +1.0 ± 0.3 | +1.3 ± 0.5 | +1.8 ± 0.6 |

**Table 4.** Clean and contaminated beams and a deep tumor, enriched boron, per epithermal neutron. Gold ratios: 20 mg Au/g over trace gold, seed-paired, mean ± standard error (ten seeds; five for the contaminated beams), dose to tissue. Cell-scale maximum: particles on the nuclear envelope, 10 nm, 20 mg Au/g, reference cell. † Healthy tissue at 10 ppm in every column, so the 20 ppm column has a tumor-to-normal ratio of 2:1.

|  | Clean, 3 cm | IAEA target, 3 cm | Upper level, 3 cm | Clean, 8 cm | Clean, 3 cm, 20 ppm B |
|---|---|---|---|---|---|
| Contaminant share of tumor dose, fast / photon / thermal | — | 2.4 / 2.3 / 5.0% | 12.2 / 11.8 / 4.0% | — | — |
| Tumor dose relative to clean beam | 1 | 1.106 | 1.389 | 0.364 | 0.538 |
| Boron share of tumor dose | 77.4% | 74.4% | 62.4% | 68.2% | 58.8% |
| T:R, physical | 3.14 ± 0.08 | 2.91 ± 0.06 | 2.23 ± 0.03 | 2.42 ± 0.09 | 1.67 ± 0.05 † |
| T:R, RBE-weighted | 7.31 | 6.46 | 4.23 | 5.62 | 3.38 † |
| Gold: tumor dose, prompt | 1.060 ± 0.004 | 1.055 ± 0.006 | 1.049 ± 0.005 | 1.053 ± 0.005 | 1.139 ± 0.005 |
| Gold: boron dose | 0.973 ± 0.002 | 0.970 ± 0.003 | 0.971 ± 0.003 | 0.985 ± 0.002 | 0.980 ± 0.005 |
| Gold: electron dose, prompt | 1.455 ± 0.016 | 1.400 ± 0.028 | 1.258 ± 0.017 | 1.228 ± 0.017 | 1.461 ± 0.010 |
| Gold: RBE-weighted tumor dose, prompt | 1.001 ± 0.003 | 0.998 ± 0.003 | 1.000 ± 0.003 | 1.009 ± 0.002 | 1.038 ± 0.005 |
| <sup>198</sup>Au decay, share of tumor dose | 9.9% | 9.4% | 8.2% | 6.5% | 16.1% |
| Gold: tumor dose, including<sup>198</sup>Au | 1.177 ± 0.005 | 1.165 ± 0.008 | 1.142 ± 0.006 | 1.127 ± 0.008 | 1.359 ± 0.009 |
| Gold: RBE-weighted, including<sup>198</sup>Au | 1.037 ± 0.003 | 1.032 ± 0.004 | 1.031 ± 0.003 | 1.033 ± 0.003 | 1.116 ± 0.006 |
| Gold: RBE-weighted T:R, prompt | 0.986 ± 0.006 | 0.981 ± 0.007 | 0.990 ± 0.005 | 0.985 ± 0.005 | 1.023 ± 0.007 |
| Gold: RBE-weighted T:R, including<sup>198</sup>Au | 1.018 ± 0.006 | 1.012 ± 0.008 | 1.019 ± 0.005 | 1.007 ± 0.005 | 1.097 ± 0.009 |
| Cell-scale maximum, % of boron dose, prompt / incl. <sup>198</sup>Au | 0.38 / 0.58 | 0.40 / 0.61 | 0.56 / 0.76 | 0.48 / 0.62 | 0.92 / 1.43 |

A gold sphere of radius R = 5, 10 or 25 nm (diameters 10, 20 and 50 nm) was placed at the center of a 52 µm water cube. Gold was transported using a Livermore condensed-history model, and the fluorescence and full Auger cascade and particle-induced x-ray emission were generated in all cases, regardless of production cut, and production-cut tables were extended to 100 eV. Water within 1 µm from the particle was transported using the track-structure models for water from Geant4-DNA (option 4) [39] while water beyond 1 µm was transported using Livermore models. A usual strategy followed in GNP studies is to use condensed history physics for the nanoparticle and Geant4-DNA for the water [40].

The organ scale is connected to the model via the tumor spectra (Fig. 1). The energies of the particles were sampled from the fluence spectrum scored in the tumor region of the 20 mg Au/g run for each particle type (photons and electrons above 1 keV, and neutrons). Energies of photons and electrons resulting from the decay of ^198^Au were scored separately and only the corresponding decay results are entered. The simulation was analog (all the particles weights were exactly 1) and it was performed in two phases:

Stage A, emission. The source was a parallel beam with the cross section of the particle as its footprint, so that every primary particle crosses it. Position, direction and energy of every particle emerging from it was recorded and the energy absorbed in the gold was scored.

Stage B, transport. The stage-A record was the source. The particles and their offspring were transported through water, and the energy deposition was recorded in concentric shells. There were 466 shells of 2.146 nm out to 1 µm and 250 shells of 100 nm out to 25 µm.

Two models were used for simulating the de-excitation: model of evaluated capture final states (no conversion) and model of PhotonEvaporation (with internal conversion and subsequent atomic relaxation). The second is used as primary and the first as a sensitivity test. The neutron channel was simulated with R = 25 nm and scaled by gold volume, to which the capture rate is proportional (size dependence of conversion-electron escape was neglected). The decay of ^198^Au nuclei inside the particle was simulated separately, with 1 nucleus decaying for every capture. The capture rate per particle was taken from the gold captures counted in the organ-scale tumor, because sampling the tumor neutron spectrum for stage A gave 25% fewer captures (organ-scale count 1.34 times the stage-A rate). For each 1 nucleus decaying, the particle released 0.33 MeV by electrons and 0.40 MeV by photons, and the energies of the released particles and absorbed by the antineutrino add up to the energy of the decay with errors of less than 0.2%. The contribution of α and ^7^Li ions crossing the particle was negligible and was simulated separately.

A single stage-A history provides fluence 1/(πR^2^) to the particle. The dose contributed by a single particle of type p at the distance r is

D_p(r) = E_p(r) · πR^2^ · Φ_p / m(r),

Here E_p(r) is the stage-B energy per stage-A history, Φ_p is the tumor fluence of particle type p per source neutron from the organ-scale run, and m(r) is the mass of the shell that is in stage B. Then D_p is expressed in units that are the same as all of the organ-scale doses, in units of Gy per source neutron. The shapes of the 5 and 10 mg Au/g were the same as the 20 mg Au/g and were rescaled by each arm’s tumor fluence. For the contaminated beams, the photon and electron channels were scaled by the ratio of the contaminated to the clean tumor fluence of the source particle above 1 keV. The neutron-capture channel and every ^198^Au decay channel were scaled by the ratio of gold capture rates. These rates were obtained by folding each tumor neutron spectrum with the ^197^Au capture cross section, and the fold was used only as a ratio between beams.

Validation and benchmark. For 100 keV photons on the 50 nm particle, the ratio of K x-rays to K photoelectrons leaving the particle was 0.950 ± 0.013. The tabulated K-shell fluorescence yield of gold is 0.964 [41]. The energy leaving the particle plus the energy absorbed in it matched the energy of the interacting photons within 0.3%. We also compared the emission with the multi-code intercomparison of Rabus et al. [42]. For monoenergetic photons of 30 and 50 keV, the model emitted 1.46 and 1.39 electrons above 2.2 keV per photon interaction in the 50 nm particle. The intercomparison reported 1.45 ± 0.05 and 1.41 ± 0.04 for 50 and 100 kVp x-ray spectra. The comparison is approximate because we used monoenergetic photons in place of the spectra. Below 2.2 keV it emits half the intercomparison mean because no electron below 1 keV escapes the gold in this model, which is consistent with the default in Geant4 of using a lower limit on electron energy and, in this model, the energy of these electrons is deposited within the particle rather than in the first few nanometers of water.

In a tissue composed of spherical cells (R_cell = 5 µm) having a nucleus with a radius of 2.5 µm, all gold was assumed to be inside cells at the tissue-average concentration, (N = C ρ V_cell / m_GNP particles per cell, tissue-average gold mass fraction, C (no units), and its density, ρ, in units of pg/µm^3). The energy a particle at distance d from the center of the nucleus deposits in the nucleus is implied by its radial kernel, and the fraction of each kernel shell in the nucleus, f(r; d) = [R_n^2^ − (d − r)^2^] / (4dr), when it is clipped between 0 and 1. Three placements were compared: uniform in the cytoplasm; on the nuclear envelope (d = R_n + R); and uniform throughout the whole cell which should reproduce the tissue-average dose, which is a check. Particles in other cells were treated as a continuum at the tissue concentration beyond the cell radius. At cell scale only energy deposited within the range of 25 µm kernel was treated. Energy carried further (long electron tails, fluorescence, and the MeV capture gammas, most of which leave the tumor) is uniform over any cell and is part of the organ scale result.

The organ-scale gold runs already contain the tissue-average dose from the gold. The cell model therefore reports the redistribution, the nuclear dose for a given placement minus the tissue-average dose from the same particles, which adds to the organ-scale result. For uniform placement this is zero by construction; numerically it was within 0.2% on a test kernel.

Statistical uncertainty of the cell-scale results is set by the number of emission events in each stage-A record and was taken as its Poisson value; for an earlier version of the kernels, splitting each emission record into five disjoint subsets, transporting each through stage B separately and taking the standard error over subsets gave 0.8–1.8%, consistent with that estimate. The reference cell (radius 5 µm, nucleus 2.5 µm) was varied in a sensitivity analysis: cell radius 4–8 µm and nucleus-to-cell radius ratio 0.3–0.7. The gold load of a single cell was also varied relative to the tissue average, with its neighbors kept at the average, to find the load at which gold would add 10% of the boron dose to that cell’s nucleus.

Relative biological effectiveness (RBE)-weighted doses used the factors conventional in BPA-based BNCT treatment planning [2,43,44]: compound biological effectiveness 3.8 for boron dose in tumor and 1.3 in normal tissue, 3.2 for proton and heavy-recoil dose, and 1.0 for photon and electron dose, including electrons from gold and the ^198^Au decay dose. The decay dose is delivered over days at low dose rate (mean life 3.9 d), which this weighting does not account for (see Discussion). In the reference volume, ^7^Li dose was taken as 0.571 times the scored alpha dose (see Results), and the non-boron dose was split among components in the proportions measured in the tumor.

## 3. Results

The neutrons thermalize in the first centimeters of the phantom when on the clean beam. The peak thermal fluence on the axis is at 2.1 cm (on a 1 cm moving average of the 2 mm bins) and the fluence at the tumor center is 95% of the peak. The thermal fraction of the neutron fluence is 0.37 at the entrance and 0.79 at 3 cm.

For all five material definitions, the ^7^Li-to-alpha dose ratio in the tumor was 0.5707 ± 0.0129, while the energy partition of the capture process was 0.571. The boron-attributable tumor dose by subtraction (enriched minus boron-free) was consistent with the filtered alpha and ^7^Li scorers, the difference being the 0.478 MeV capture gamma, which is boron-attributable but without accompanying ion. Enrichment increased the tumor alpha dose by a factor of 4.92 ± 0.19, which is compared to the expected value of 5.00 (5.19 × 0.963) if boron self-shielding is taken into account: enriched boron at 50 ppm reduced the thermal fluence through the tumor by 5.0 ± 0.2% relative to no boron.

Enriched boron provides a therapeutic dose of 77.4% of the dose to the tumors (41.2% for natural), and a physical T:R of 3.14 ± 0.08 (1.69 ± 0.05 natural). Boron accounted for about 38% of the reference-volume dose (2.163 × 10^−8^ Gy enriched vs 1.347 × 10^−8^ Gy boron-free); without boron in healthy tissue the physical T:R would be about 5 rather than 3.14. The alpha dose ratio between tumor and reference, 6.11 ± 0.26, is greater than the concentration ratio of 5:1 due to the beam-profile factor: the reference volume, which extends from 1.7–4.7 cm off axis in a 6 cm radius beam is located in lower thermal fluence than the tumor. With nitrogen removed, the tumor proton dose fell to 0.35% of its value.

On the axis, the dose rises within one 2 mm bin at each tumor face, is highest just inside the front face and falls by about 20% toward the back face, following the thermal fluence (Fig. 3). Averaged over the tumor, the enriched dose is 4.6 times the boron-free dose; outside the tumor it is about 1.5 times.

**Figure 3.**
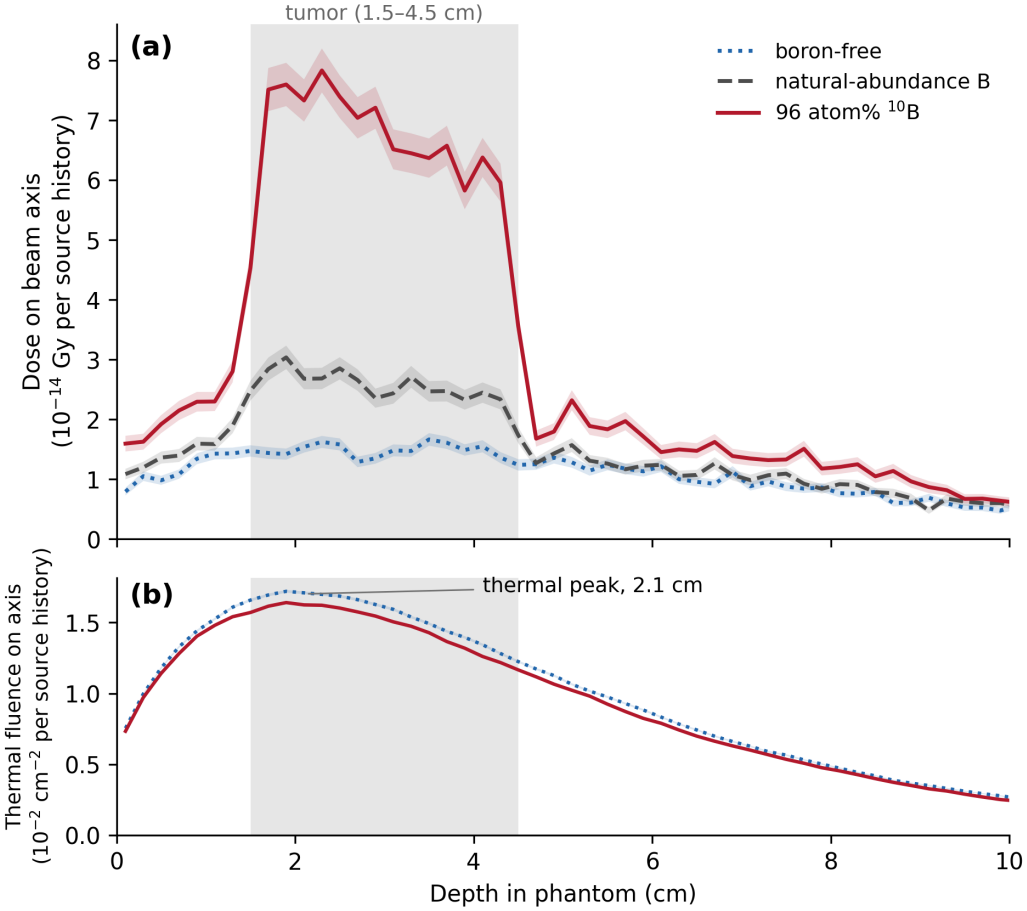
(a) Dose on the beam axis for boron-free, natural-abundance and enriched boron, clean beam; bands ±1σ. (b) Thermal (< 0.5 eV) neutron fluence on the axis, boron-free and enriched; the dip across the tumor is boron self-shielding. Shaded: tumor (1.5–4.5 cm depth). Cropped at 10 cm.

The physical tumor dose rose, with gold concentration and was 6.0 ± 0.4% at 20 mg Au/g (Table 3, Fig. 4). Two channels went in opposite directions. At 20 mg Au/g, boron and nitrogen doses decreased (by 2.7% and 2.4%), due to ^197^Au competing for thermal neutrons and capturing neutrons at its 4.9 eV resonance before they thermalize, reducing the thermal fluence through the tumor by 2.1%, while the tumor recorded 4.1 × 10^−3^ gold captures per source neutron against 3.9 × 10^−3^ boron captures. An increase in electron dose of 45% was observed. Most of the rise is due to ^197^Au capture gammas absorbed in the tumor, which have an energy of 6.5 MeV per capture, and about 2.7% of their energy absorbed in the 3 cm tumor is responsible for this. The remainder, 13% (see below), is due to interactions between photons and electrons in the gold itself. About four units of electron dose were recovered for each unit of boron dose removed for gold in physical dose. This is very close to the boron CBE, so the RBE-weighted prompt dose was unchanged (+0.1 ± 0.3% at 20 mg Au/g).

**Figure 4.**
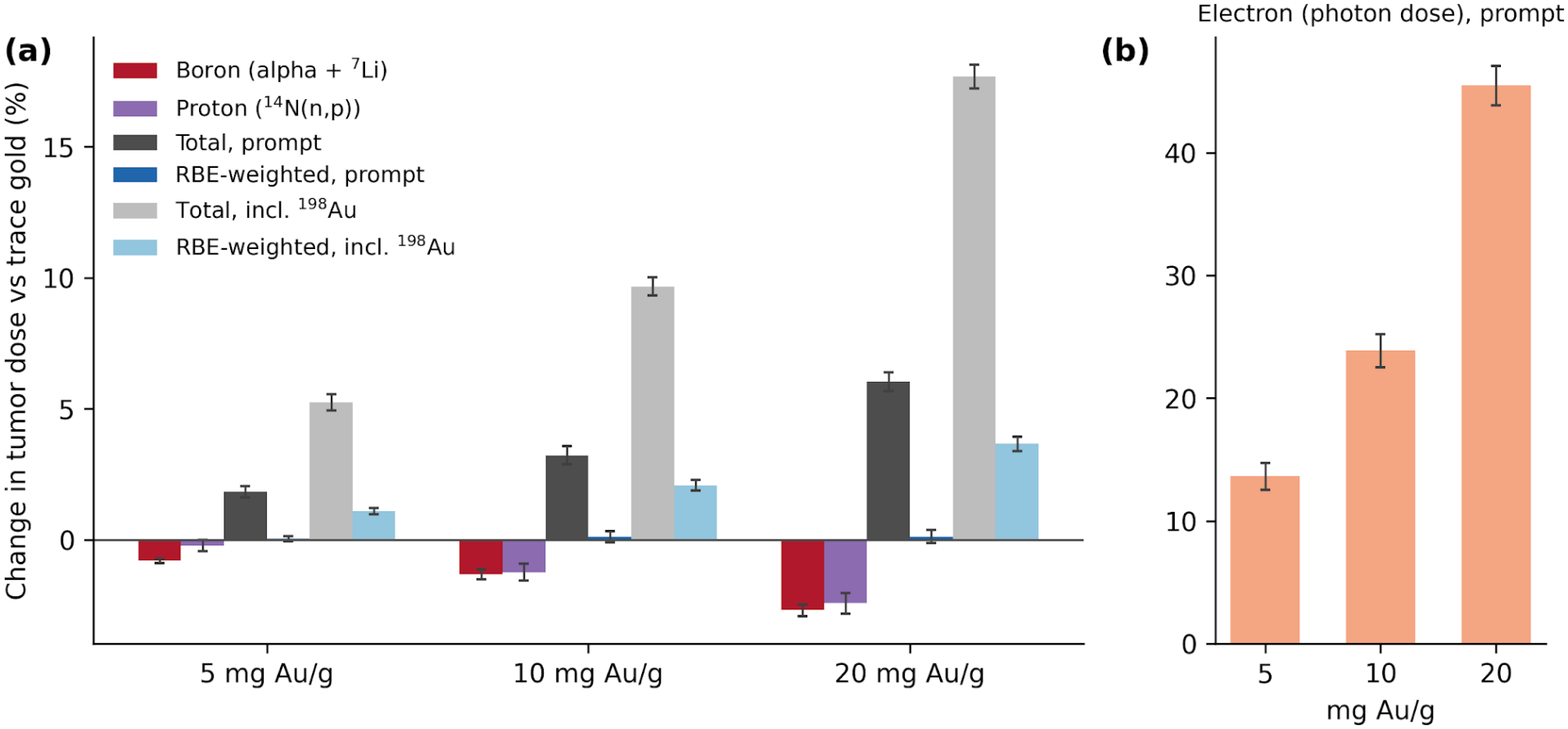
Change in tumor dose when gold is added, relative to the trace-gold run with the same seed (50 ppm enriched boron, tumor at 3 cm depth, clean beam, dose to tissue): (a) boron, proton, total and RBE-weighted dose, during irradiation (prompt) and including the time-integrated dose of ^198^Au decay; (b) electron (photon) dose, prompt, on its own scale. Error bars: ±1 standard error over ten seed pairs. Values in Table 3.

Each gold capture leaves a ^198^Au nucleus, which beta decays to ^198^Hg in the tumor after the irradiation. Its time-integrated dose was 3.2%, 5.9% and 9.9% of the tumor dose at 5, 10 and 20 mg Au/g. Including it, gold raised the physical tumor dose by 5.3 ± 0.3%, 9.7 ± 0.4% and 17.7 ± 0.5%, and the RBE-weighted dose by 1.1 ± 0.1%, 2.1 ± 0.2% and 3.7 ± 0.3%.

The gold also adds dose to tissue that contains none of it. The reference volume, which contains no gold, received 0.1 ± 0.4%, 1.1 ± 0.6% and 2.3 ± 0.7% more prompt dose at 5, 10 and 20 mg Au/g from capture gammas leaving the tumor, and ^198^Au decay added at most another 0.4%. The tumor gained more, so the physical T:R rose: by 1.7 ± 0.5%, 2.2 ± 0.7% and 3.8 ± 0.8% from the prompt dose, and by 5.0 ± 0.5%, 8.3 ± 0.7% and 14.7 ± 1.0% including decay. RBE-weighted, the T:R fell by 1.4 ± 0.6% at 20 mg Au/g from the prompt dose, because the gold replaces boron dose (CBE 3.8 in tumor) with photon dose (weight 1.0) that also reaches the reference volume, and rose by 1.8 ± 0.6% including decay (Tables 3 and 4).

The contamination increased the tumor dose by 10.6% at the IAEA target level and 39% at the upper level, mostly due to non-selective contamination (Table 4). At the upper level, fast neutrons and beam photons contributed 12.2% and 11.8% of the tumor dose, the boron contribution decreased from 77% to 62%, and the physical and RBE-weighted T:R values went down from 3.14 to 2.23 and 7.31 to 4.23. Gold had nearly the same effect on the contaminated beam as on the clean beam (20 mg Au/g, five seeds, Table 4). On the contaminated beams, the electron dose without gold is bigger and hence the fractional rise in electron dose when gold is introduced to the beams is smaller.

Deep tumor. At 8 cm, the tumor dose was 36% of that at 3 cm and the photon field received a higher proportion of the dose: electrons 27.6% of the tumor dose compared to 17.7%, and boron 68.2% compared to 77.4% (Table 4). Gold behaved as at 3 cm (ten seeds, Table 4, Fig. 5).

**Figure 5.**
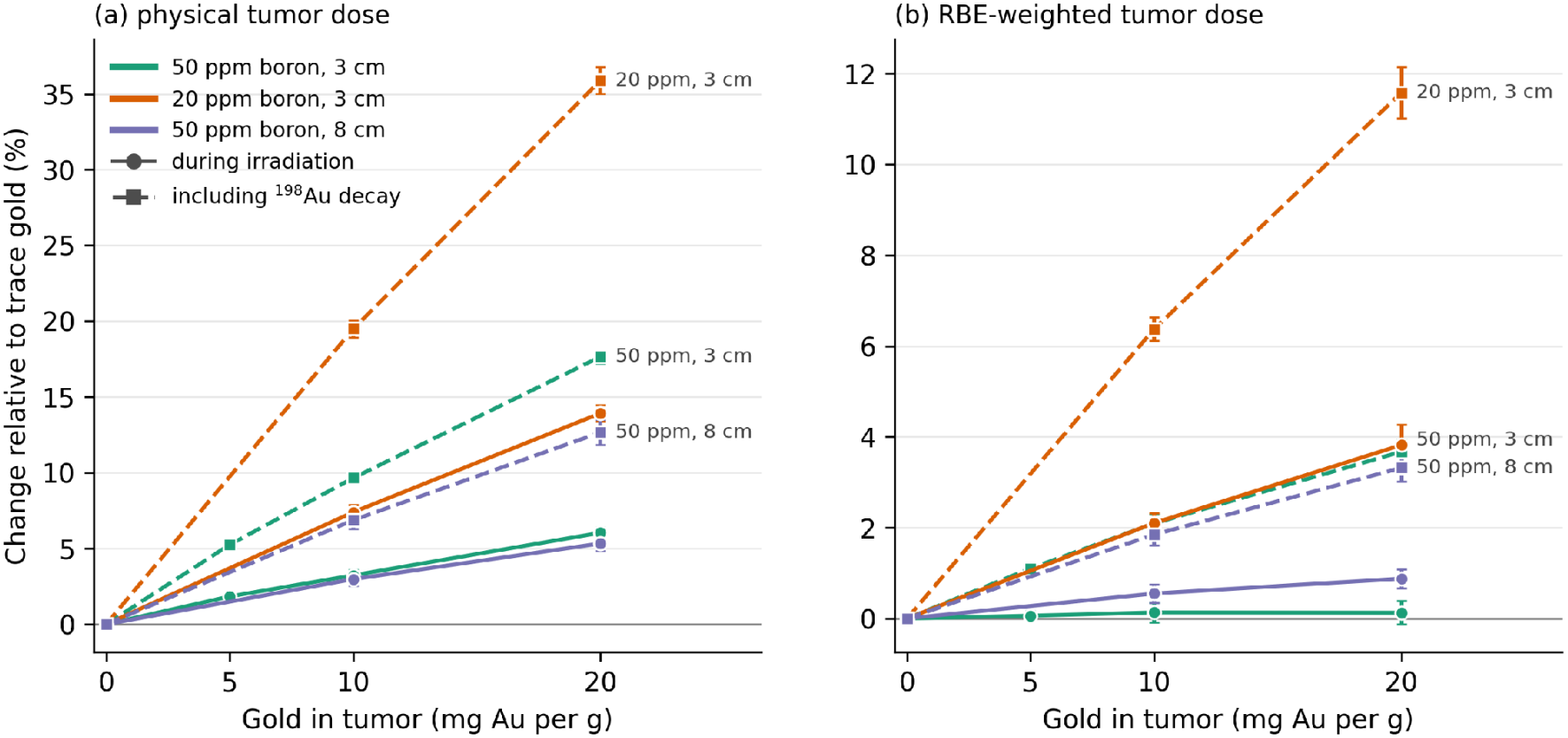
Tumor dose with gold relative to trace gold, dose to tissue, clean beam, as a function of gold concentration, for 50 ppm boron at 3 cm and 8 cm depth and 20 ppm boron at 3 cm: (a) physical, (b) RBE-weighted. Solid: during irradiation; dashed: including the time-integrated dose of ^198^Au decay (complete decay, gold retained, weight 1.0). Error bars: ±1 standard error over ten seed-paired runs.

Lower boron. At 20 ppm, the boron share of the tumor dose fell to 59% and the electron share rose to 33%; more gold captures were recorded for the tumor than for the boron at 10 mg Au/g (2.3 and 4.2 × 10^−3^ per source neutron at 10 and 20 mg Au/g, respectively, against 1.6 × 10^−3^ per source neutron for the boron). Here gold increased the RBE-weighted dose and the physical dose. During irradiation the physical tumor dose rose by 7.4 ± 0.5% and 13.9 ± 0.5% at 10 and 20 mg Au/g, the boron dose fell by 0.9% and 2.0%, the electron dose rose by 24% and 46%, and the RBE-weighted dose rose by 2.1 ± 0.2% and 3.8 ± 0.5%. ^198^Au decay supplied 10.1% and 16.1% of the tumor dose. With it, the physical tumor dose rose by 19.5 ± 0.6% and 35.9 ± 0.9% and the RBE-weighted dose by 6.4 ± 0.3% and 11.6 ± 0.6% (Fig. 5). The physical T:R rose by 6.9 ± 0.5% and 11.6 ± 1.0% from the prompt dose, and by 18.7 ± 0.7% and 32.6 ± 1.4% including decay.

The contribution (dose) from a single particle decreases sharply, for all sizes and channels, as a function of distance from its surface (Fig. 6). At the surface, during irradiation, it is 2.5%, 1.2% and 0.4% of the tumor-average boron dose for 50, 20 and 10 nm diameter particles, respectively, and 3.7%, 1.7% and 0.6% with the ^198^Au decay. It is below 10^−3^ of the boron dose at 100 nm from the surface, and 1 µm below 10^−5^.

**Figure 6.**
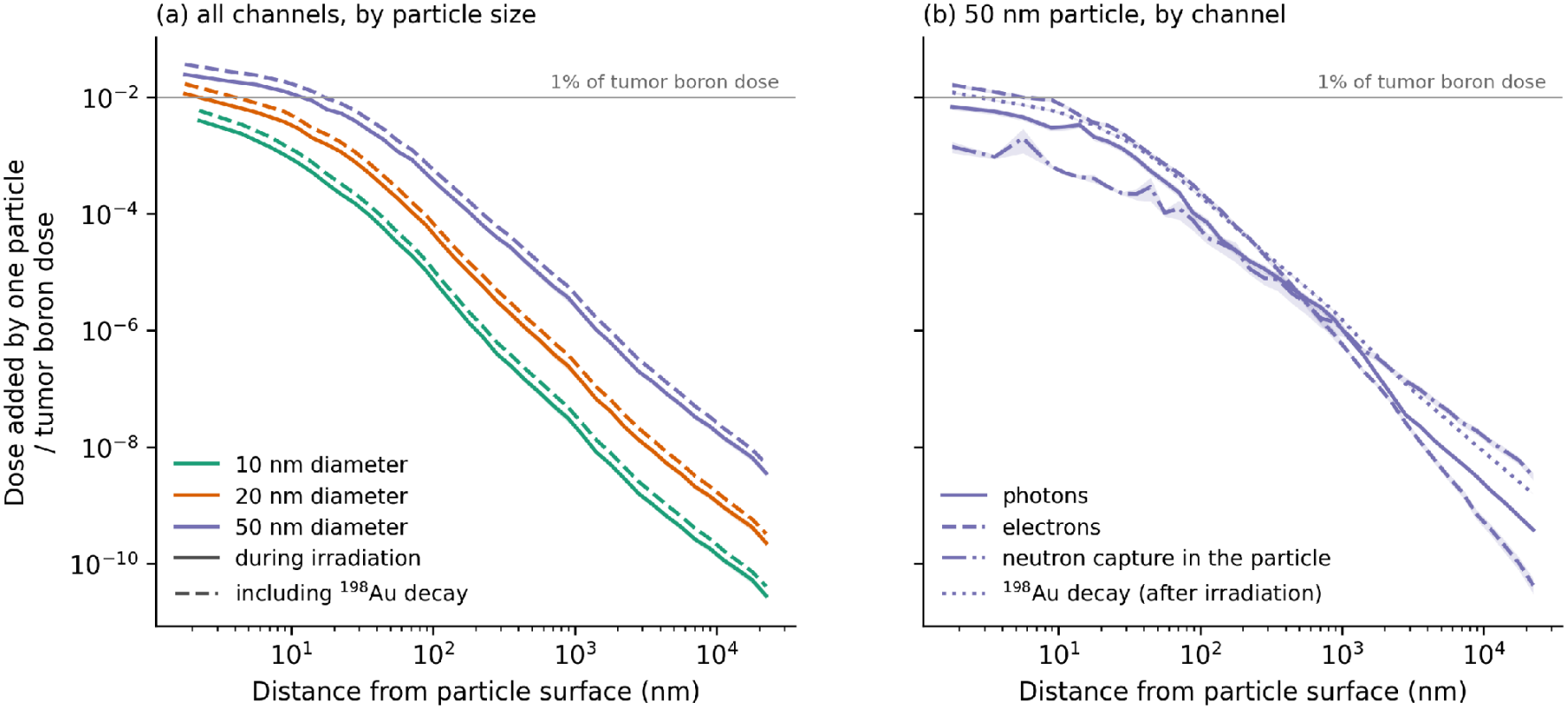
Dose added by a single gold nanoparticle as a function of distance from its surface, as a fraction of the tumor boron dose to tissue at 20 mg Au/g: (a) all channels, by particle size, during irradiation (solid) and including ^198^Au decay (dashed); (b) the 50 nm particle by channel (neutron capture with internal conversion; ^198^Au decay inside the particle together with decay photons and electrons from the surrounding gold). Shaded: ±1σ statistical uncertainty, with shell uncertainties added linearly within each plotted bin (a conservative estimate); where no band is visible it is narrower than the line.

The energy lost by gold photon traversals is approximately eight times that lost by electron traversals, but most of it is lost by Compton electrons with ranges of millimeters, with only about 12% deposited within 25 µm. Neutron capture releases far more energy, almost all as MeV gammas that leave the cell. When considering the internal conversion, the capture prompt channel remains the largest channel among the three channels within 25 µm of particle: 1.6 × 10^−19^ MeV per 50 nm particle per source neutron, while the photon and electron prompt channels are 3.0 × 10^−20^ and 1.5 × 10^−20^, respectively. Per ^198^Au decay, the particle emits 0.33 MeV in electrons, and 2.7% of it (9 × 10^−3^ MeV) is deposited within 25 µm. As expected when self-absorption in the particle is small, the rate of photon or electron emission per gram of gold was independent of particle size within 4%. This emission contributes 13% of the prompt electron dose (see above) the gold will add at 20 mg Au/g, the remaining is ^197^Au capture gammas absorbed by the tumor.

If particles are deposited on the nuclear envelope, the energy locally deposited inside the nucleus is 1.2–1.4-fold more concentrated than the energy in the rest of the tissue, whereas locally deposited energy in the cytoplasm is reduced to 0.87–0.92. Particles on the nuclear envelope add 0.27–0.38% of the boron dose to the nucleus of the reference cell (20 mg Au/g, 50 ppm boron) during irradiation; 0.43–0.58% including ^198^Au decays. The additions scale with concentration: 0.06–0.08% at 5 mg Au/g and 0.13–0.17% at 10 mg Au/g during irradiation, 0.10–0.12% and 0.20–0.26% including decay. The nucleus dose enhancement factor is then the organ dose enhancement factor plus at most 0.003 during the irradiation (1.063 vs. 1.060 at 20 mg Au/g), and at most 0.004 including decay (1.181 vs. 1.177). Uniform placement matched the tissue average within 0.2% in all cases. The statistical uncertainty of the cell-scale value is determined by the number of events in each stage-A record (1700–10 600 events per channel and size), 1-2.5%.

The redistribution is cell geometry dependent as with the case of kilovoltage photons [15]. It is from +0.02% to +2.5% of the boron dose in the cell during irradiation, and to +3.8% after irradiation and decay, for cell radii of 4–8 µm and nucleus-to-cell radius ratios of 0.3–0.7. The maximum values are associated with a small nucleus in a large cell which means that the gold of the large cytoplasm is concentrated around a small target. The greatest prompt addition is 0.6% of the RBE-weighted tumor dose. At 20 ppm B, the additions are larger as a proportion, respectively, of the smaller B dose: 0.9% of the cell dose during irradiation for the reference cell and 1.4% including decay; and at most 6.0% and 9.4% over the cell geometries, weighted as electron dose, the largest addition is 1.2% of the RBE-weighted tumor dose during irradiation, against the 3.8% gold additions in bulk. For the added nuclear dose, including decay, to reach 10% of the boron dose at 50 ppm, a single cell would have to hold 49–673 mg Au/g, 2.5 to 34 times the highest tissue-average concentration considered.

If all locally deposited gold energy from particles on the nuclear envelope (20 mg Au/g) were counted in the nucleus, it would be 1.3–1.4% of the tumor-average boron dose during irradiation, and 1.9–2.1% including decay, for the reference cell, and at most 5.3% over the cell geometries considered.

## 4. Discussion

In photon beams, GNPs enhance dose by turning photons into short-range electrons close to the particles. In a BNCT field this route is minor.

There is little low-energy photon field for the gold to amplify: the photoelectric effect will provide a large dose enhancement for photon energies in the kilovoltage range and a small dose enhancement for photon energies in the megavoltage range [9,11]. This “nanoscale hot spot” that drives GNP radiosensitization under kilovoltage beams only exists at a few percent here and vanishes within 100 nm of the particle. Placing particles on the nuclear envelope added no more than 0.4% of the boron dose to the reference cell, at most 0.6% if including decay, and less than 4% in all the cell geometries considered. Gold taken up into endosomes forms clusters, and under megavoltage photons, act as a homogeneous mixture of gold and water [45], which is what the organ-scale model represents. Instead, gold serves as a second tumor neutron absorber, and its capture products add dose, both during the irradiation (capture gammas) and later, via the beta decay of ^198^Au.

Zaboronok et al. observed no effects of ~50 nm GNPs on BNCT cell killing [21]. Their cells were exposed to gold at 50 µg Au/mL, approximately a hundred times lower than the lowest concentration reported here, and cells were not within a volume of gold loaded tumor. Under those conditions the bulk gain and the decay dose would not be apparent to the cell sample and the nuclear addition is only ~0.1% of the boron dose at 5 mg Au/g.

Gold does not solve the problem it was proposed for. Local gold doses will not be able to compensate for cells with low levels of ^10^B, because at most only a few percent of the boron dose is deposited into the nucleus. The dose of gold brought to the tumor, however, is not dependent on boron uptake, and is delivered to the boron-poor cells as well. The gains from gold need high gold concentrations with the largest of 20 mg Au/g, being approximately three times the 7 mg Au/g obtained in mouse tumors following intravenous injection [8]. The more direct approach is improving boron delivery, which can be accomplished using carriers that are not reliant on L-type amino acid transporter (LAT1) [46], local administration [47] or intraoperative irradiation [33]. Gold can be used as a carrier of boron [16–18], as an activation marker for dosimetry [21], and if it can be administered in large amounts, an adjunct capable of producing a decay dose that is limited to the tumor.

Pancreatic cancer motivated the choice of depths. Its tumors are hypoxic [48], and well-oxygenated cells respond to low-LET radiation 2.5–3 times better than anoxic cells [49], while BNCT, including intraoperative BNCT with the tumor exposed surgically, has been proposed for unresectable disease [33,46,47]. The 3 cm case corresponds to that intraoperative setting; a tumor treated through the abdominal wall lies nearer the 8 cm case.

Beam. This is an idealized 1/E spectrum and not a facility beam. The contamination is introduced as bounded contamination, and the spectral shapes are selected for definiteness. At the upper contamination level the tumor photon fluence was 1.7 times that of the clean beam, yet the cell-scale additions rose by only 49% during irradiation and 31% including decay (reference cell of 0.56% and 0.76%) at the high end of the range reported for existing facilities, because of the contributions of neutron capture and ^198^Au decay, which are not photon flux dependent. For the added nuclear dose to reach 10% of the boron dose, the photon field close to the particles would need to be more than 10 times greater.

Geometry. The model uses a homogeneous slab phantom and a single spherical cell. The T:R incorporates a beam-profile factor, since the reference volume is located at lower thermal fluence than the tumor, and a tumor-to-normal boron ratio of 5:1 (higher than the clinical mean of ~3; see Methods). Because the reference volume lies 2 mm from the tumor, the tumor affects the T:R in two opposite ways. The reference volume spans 1.7–4.7 cm off axis, where the thermal fluence is about 18% lower than in the tumor, which lowers its boron dose and raises the T:R. It also receives radiation that leaves the tumor (capture gammas from ^10^B and gold and, in the gold arms, ^198^Au decay), which raises its dose and lowers the T:R. The gold part of this crossfire was measured: with no gold of its own, the reference volume received 0.1 ± 0.4%, 1.1 ± 0.6% and 2.3 ± 0.7% more prompt dose at 5, 10 and 20 mg Au/g, plus at most 0.4% from decay. The ^10^B part was not separated, because the boron-free run removes boron from both volumes. The T:R values are therefore specific to this placement; a reference volume further from the tumor, at matched thermal fluence, would remove both effects. At 8 cm the ^198^Au decay dose was a smaller share of the tumor dose than at 3 cm, because gold captures fell faster with depth than the tumor dose. Tumors that can be injected directly are a more realistic first target.

The physics of nanoscale gold. Track-structure models for gold were not used. Transportation of gold has been performed using condensed-history models and using full atomic relaxation; these models are the least reliable for sub-keV electrons [50] and electrons below 1 keV do not leave the particle in this model. The emission above 2.2 keV is consistent with a multi-code intercomparison and the missing sub-keV electrons have ranges of tens of nanometers in water, influencing the first shells of the kernel, but not the nuclear dose. Water in the vicinity of the particle (1 µm) was transported by means of the track structure. Reporting dose to the gold–tissue mixture rather than to the tissue will underestimate the gain (4.5% rather than 6.0% at 20 mg Au/g) and almost double the apparent boron loss (4.3% vs. 2.7%), due to the inclusion of the mass of the gold.

Thermal neutron scattering. Hydrogen was treated as a free gas; bound-atom scattering laws would modify the thermal spectrum and the depth of the thermal peak. All gold, boron and contamination comparisons were performed on the same physics, so the free-gas approximation applies equally to every arm, and ratios between arms are expected to be less sensitive to it than absolute doses; this was not tested directly.

^198^Au decay. Following irradiation, a ^198^Au nucleus has been left by each gold capture, with a half-life of 2.7 days and a beta particle with a mean energy of 0.31 MeV and a 412 keV gamma. The betas travel millimeters, so the dose stays in a gold-loaded tumor. The decay dose was 10% of the tumor dose for 20 mg Au/g and 50 ppm boron; 16% at 20 ppm. This is the biggest impact of gold in the model and is tumor-selective because the gold itself is. This is, in effect, in-situ production of ^198^Au nanoparticles, which have been developed as a beta-emitting therapy in their own right: injected into prostate xenografts in mice, they were retained in the tumor and, 3 weeks later, the tumor volume was found to be 82% smaller than that of the untreated controls [22].

Three qualifications apply. The low dose-rate low-LET dose is less effective per gray than the same dose given at treatment dose rates, which is not accounted for by weighting it 1.0 as is done here. And it requires the gold to remain in the tumor for days. The model does not account for normal-tissue dose from gold that has deposited in liver, spleen or other organs which are within the beam. The decay dose is proportional to the amount of gold f retained and the weighting factor w. From Table 4, the RBE-weighted gain at 20 mg Au/g is therefore about 0.1% + 3.6%·f·w at 50 ppm boron and 3.8% + 7.8%·f·w at 20 ppm. Similarly, if T_b is the biological half-life of gold, then f = T_b/(T_b + 2.7 d) and, when T_b is equal to the physical half-life, f = 0.5. At f·w = 0.5, the gain falls to about 1.9% at 50 ppm and 7.7% at 20 ppm. Three measurements would show whether this dose holds in practice: the retention of gold in the tumor over the week after irradiation (f), the effectiveness of the decay dose at its low dose rate (w), and the uptake of gold in normal organs within the beam.

Source spectra for micro model. The organ-scale electron threshold in the tumor was 58 keV; lowering it to 990 eV (1 µm cut) increased the electron channel by 10-14% and the cell-scale results by ~4%. The 20 mg Au/g spectra were used for the kernels, which were then rescaled according to the fluence for other concentrations and beam.

Biology. Weighting factors are fixed and the biological effectiveness is carrier and tissue dependent. The sign of the small RBE-weighted change from gold during irradiation depends on the boron factor, which crosses zero at a factor of 4.0 (+1.4% at 2.5, −0.5% at 5.0, 20 mg Au/g). The prompt gain is positive when boron CBE < 13 (at 20 ppm); when ^198^Au decay is included the gain is positive when boron CBE < 10 (at 50 ppm).

The hypothesis that gold increases the dose to the tumor volume without affecting cells in vitro is testable in an animal model with the tumor loaded with gold.

Limitations. Patient anatomy and organ-at-risk doses are outside the scope of this study. While the two depths were chosen with pancreatic cancer in mind (a tumor exposed intraoperatively at 3 cm and a deeper one at 8 cm), the model has no pancreas-specific anatomy, so the results apply to any tumor at these depths with similar boron and gold uptake.

## 5. Conclusion

In a multiscale MC model of BNCT, gold nanoparticles at 5–20 mg Au/g produced a small and conditional increase in the tumor dose, but not through the nanoscale dose enhancement seen in photon beams. During irradiation the gold competed with ^10^B for neutrons, and the electron dose it added more than replaced the boron dose it removed. With conventional weighting, the RBE-weighted gain during irradiation is nil at 50 ppm and 3.8% at 20 ppm. The largest effect was the decay of ^198^Au in the tumor after irradiation, which added 10% of the tumor dose at 50 ppm and 16% at 20 ppm if all gold stays in the tumor. The dose deposited close to the particles was at most a few per cent of the local boron dose. Placing particles on the nuclear envelope changed the nuclear dose by less than 1% of the dose of boron in the reference cell at 50 ppm boron. Gold in BNCT is therefore a neutron-activated source of tumor dose and not a local dose enhancer. Its value depends on reaching 10 to 20 mg Au/g in the tumor, on the gold staying there for several days and on the biological effect of the low-dose-rate decay dose. All three were assumed in this study and not modeled.

## Conflict of interest

The authors declare no competing interests.

## Funding

This research received no external funding.

## Ethical statement

This study is computational and involved no human participants or animals.

## Data availability statement

The TOPAS parameter files, analysis scripts and results that support the findings of this study are available from the corresponding author upon reasonable request.

**Table S1.** Monte Carlo reporting items following AAPM TG-268 [28].

| Item | Description |
|---|---|
| Code, version | TOPAS 3.9 on Geant4 10.7.p03 (x86-64 build, Apple M5, 7–9 threads); Geant4-DNA (option 4) for water within 1 µm of the nanoparticle |
| Validation | <sup>10</sup>B and<sup>197</sup>Au thermal cross sections checked against the library (3842.6 b, 98.67 b); <sup>197</sup>Au capture energy 6.51 MeV (PhotonEvaporation) vs Q-value; <sup>7</sup>Li/alpha dose ratio 0.571; source spectrum flat per unit lethargy (phase-space check); K x-ray/K photoelectron ratio 0.950 ± 0.013 vs fluorescence yield 0.964; energy balance within 0.3%; electron emission vs the Rabus et al. intercomparison (1.46 and 1.39 vs 1.45 ± 0.05 and 1.41 ± 0.04); <sup>198</sup>Au decay energy balance within 0.2%; uniform-placement cell check within 0.2% |
| Timing | 10<sup>6</sup>-history organ-scale run: 15–45 min |
| Geometry | 20 × 20 × 20 cm<sup>3</sup> tissue phantom, entrance face 15 cm from the source plane; Pb annular collimator (inner radius 6 cm, outer 15 cm, 10 cm thick); 3 × 3 × 3 cm<sup>3</sup> tumor at 3 cm (and 8 cm) depth on axis; same-size reference volume 3.2 cm off axis, 2 mm gap. Cell scale: gold sphere R = 5, 10, 25 nm at the center of a 52 µm water cube |
| Materials | Table 1 (four-element tissue, 1.04 g/cm<sup>3</sup>); 50 ppm (tumor) and 10 ppm (healthy) boron, 96 atom% <sup>10</sup>B; gold 5, 10, 20 mg Au/g by ideal mixing (1.045–1.060 g/cm<sup>3</sup>); trace-gold reference arm 10<sup>−9</sup> |
| Source | Parallel 12 cm diameter beam; 1/E from 0.5 eV to 10 keV, 512 equal-lethargy lines. Contamination: fast neutrons 1/E 10 keV–2 MeV, 2.223 MeV photons, 293.6 K Maxwellian thermal neutrons, weighted by free-beam kerma (IAEA TECDOC-1223 target and upper levels). Cell scale: tumor photon, electron (> 1 keV) and neutron spectra from the 20 mg Au/g run; <sup>198</sup>Au decay at rest |
| Cross sections | G4NDL 4.6 (JEFF-3.3) below 20 MeV; G4EMLOW 7.13 (EPDL97, EEDL, EADL); hydrogen as a free gas (no S(α,β)) |
| Physics and transport parameters | G4em-livermore; g4h-phy_QGSP_BIC_HP; g4h-elastic_HP; g4ion-binarycascade; g4stopping; g4decay; g4radioactivedecay (gold arms); PhotonEvaporation for capture de-excitation (gold and trace-gold arms). Range cut 50 µm (organ scale). Cell scale: Livermore in gold with fluorescence, full Auger cascade and PIXE; production-cut tables extended to 100 eV; Geant4-DNA option 4 within 1 µm, Livermore beyond |
| Variance reduction | None; analog transport, all particle weights 1 |
| Scored quantities | Dose to medium in the tumor, reference volume, a 50<sup>3</sup> voxel grid and an axial 3 × 3 cm<sup>2</sup> column (100 × 2 mm bins); dose to gold-free tissue for the gold arms (DoseToMaterial, relative to trace gold); boron, proton and electron components by particle filter; <sup>198</sup>Au and<sup>14</sup>C decay dose by ancestry; thermal and total neutron fluence on axis; tumor fluence spectra; <sup>198</sup>Au and alpha production counts. Cell scale: energy in 466 shells of 2.146 nm to 1 µm and 250 shells of 100 nm to 25 µm |
| Histories | Organ scale 10<sup>6</sup> per run; gold arms 10 seeds × 2 × 10<sup>5</sup> (contamination components 5 seeds). Cell scale: stage A per particle size (R = 5, 10, 25 nm): photons 3 × 10<sup>8</sup>, 1.5 × 10<sup>8</sup>, 6 × 10<sup>7</sup>; electrons 6 × 10<sup>6</sup>, 3 × 10<sup>6</sup>, 1.5 × 10<sup>6</sup> (same counts for the<sup>198</sup>Au decay spectra); <sup>198</sup>Au decays 10<sup>6</sup> each; neutrons 4 × 10<sup>7</sup> (R = 25 nm). Stage B: each stage-A emission record transported once (1.7 × 10<sup>3</sup> to 1.1 × 10<sup>4</sup> records per photon or electron run, 736 for neutrons, 10<sup>6</sup> for<sup>198</sup>Au decays) |
| Statistical uncertainty | History-by-history (TOPAS), k = 1; gold comparisons: standard error over seeds of per-seed ratios; cell scale: Poisson on emission events (subset check 0.8–1.8%) |
| Post-processing | Normalized per source history (per epithermal neutron for contaminated beams); reference-volume<sup>7</sup>Li = 0.571 × alpha; RBE weights 3.8/1.3 (boron), 3.2 (protons, heavy recoils), 1.0 (photons, electrons, <sup>198</sup>Au decay); <sup>14</sup>C decay dose removed; kernels superposed in the cell model; no smoothing or denoising |

## Notes

### Competing Interest Statement

The authors have declared no competing interest.

